# CHISEL: Constructing Homology-Informed Splits for Evaluation and Learning

**DOI:** 10.64898/2026.12.08.772287

**Authors:** Kumaresh Krishnan, Arpan Sarkar, Sean R. Eddy

## Abstract

We introduce CHISEL, a tool for splitting protein sequence databases into train, test, and validation sets at scale. CHISEL applies an independent set graph theoretic algorithm to unaligned sequences and ensures that no sequence pairs across the train, test and validation sets have statistically significant similarity between them using pairwise sequence similarity tools pHMMER, MMseqs2, BLASTp, and Smith-Waterman. Along with the software, we provide precomputed splits on two large databases, UniProtKB reference proteomes and BFD, which minimize information leakage between the train, test, and validation sets. Finally, we use these splits to quantify the effect of data leakage through protein language models on a domain annotation task.

## 1 Introduction

Evaluating the performance of machine learning methods requires splitting available data into separate training and test sets. However, appropriate train/test splits are difficult to accomplish for a new class of protein sequence analysis methods that are built on top of pre-trained protein language models (pLMs) (1–4), where a pLM is used to produce high-dimensional embedding vectors that represent input sequences or individual residues, and a task-specific method then uses those embeddings as its input. Because training new pLMs is computationally expensive, this class of methods typically takes an existing pre-trained pLM as is, and popular pLMs such as ESM-2 (1; 5) have already been trained on a comprehensive collection of available protein sequences. Thus, although the downstream task-specific model is typically trained and tested on appropriately split data sets (6; 7), the pLM itself has been trained on sequences that include the test set, and this creates opportunity for information leakage, overfitting, and performance overestimation. It would be desirable to train pLMs on appropriately partitioned sequence datasets.

For biological sequence data, training and test sets should not be just random splits, because sequences are related by evolution (8; 9). A simple random split typically results in having highly similar or even identical sequences in the training and test sets, and this does not suffice for testing how a method will generalize to detect remote homologs. Instead, train/test splits are best done using strategies that assure that there are no train/test sequence pairs more similar than some threshold. Computing a similarity-partitioned train/test set split is itself computationally expensive. For splitting large datasets of full-length protein sequences (as would be needed for training pLMs), the state of the art is to use a very fast pairwise sequence comparison method (such as MMseqs2 (10)) and single-linkage clustering based on percent sequence identity of local alignments, followed by splitting clusters or cluster representatives.

Here, we describe a sequence database partitioning method that we developed in support of work on new remote homology detection methods built on top of pLMs. This method differs from the current state of the art in three main respects. First, we take advantage of graph-theoretic “independent set” algorithms (8; 11) that have been introduced to improve on single-linkage clustering. By removing sequence nodes from a graph of pairwise similarity linkages to break bridges that join clusters, independent set algorithms can create train/test set splits where single-linkage clustering cannot. Second, we define edges in the graph by statistical significance (E-value) (12–14), not by percent identity. The percent identity of an alignment between two full-length protein sequences can be a brittle measure of their evolutionary relationship, because the sequences may share homology only in one domain (between subsequences), and a local pairwise alignment can over- or under-extend relative to the actual homologous regions in a way that strongly depends on the alignment method and scoring system (15). Edges based on detectable statistically significant similarity between full length sequences are more robust to homologous domain structure, and are especially well suited for training and testing of homology detection methods. Third, we define edges according to significant similarity detected by any of a set of pairwise local comparison methods – pHMMER (16), BLASTp (17; 18), MMseqs2 (10), and Smith-Waterman alignment (19) (ssearch36 (20)) – so that the train/test split is stringent, such that no pair of train/test sequences has detectable statistically significant local similarity according to any of these four comparison methods.

In addition to the source code for CHISEL, we also provide precomputed splits (train, test, and validation sets) for two widely used sequence databases – UniProtKB reference proteomes (21) and the Big Fantastic Database (22), henceforth referred to as URP and BFD respectively – to enable training and testing of protein sequence analysis methods, including new pLMs across various downstream tasks.

Our split is based on removing detectable pairwise sequence homology, and therefore we analyze the impact of data leakage on pLMs used in a protein domain annotation task. There is notable disparity in domain annotation sensitivity between a pipeline that uses a popular pLM (ESM-2), and the same pipeline with a pLM trained on the rigorous precomputed split instead, which emphasizes the need for protein language models to be trained on homology-informed splits to assess generalization capability in downstream tasks.

## 2 Approach

CHISEL partitions an unaligned sequence database into train, test, and validation sets using an independent set algorithm where there is no edge between sequences from different partitions.

An edge between two sequences is defined as the presence of statistically significant similarity detected by at least one of the pairwise sequence alignment tools pHMMER, MMseqs2, BLASTp and Smith-Waterman (ssearch36).

Statistical significance is determined by a threshold on E-value, the expected number of false positives when searching a query sequence against a database of specified size. We set the database size to match the size of the URP database (81, 514, 348 sequences, 32, 596, 740, 121 amino acids) for all our data splits and use an E-value significance threshold of 0.01.

The absence of an edge between two sequences A and B therefore implies that pairwise sequence alignment of A and B does not yield detectable homology with any of the four tools at an E-value lower than 0.01.

However, the lack of statistical significance does not imply that there is no homology between the two sequences. Sensitive methods like profile HMM based searches may still detect homology where pairwise sequence similarity tools fail to detect any statistically significant similarity. This is an intended feature of our data split since downstream tasks based on sequence homology need examples in train and test that are still remote homologs. This property may not be desirable in cases like 3D structure prediction where the goal is to generalize to entirely non-homologous sequences.

### 2.1 Database partitioning algorithm

CHISEL is an adaptation of COBALT (8) — an independent set graph theoretic algorithm that is designed to partition a set of nodes into two sets such that no node from one set has an edge with any node in the other set. Starting from a random order of nodes, each node is considered for assignment to one of the two sets at random. If assignment fails due to violation of the edge conditions, the node is considered for assignment to the other set. If this too fails, the node is discarded.

In COBALT, the nodes represent aligned regions from a precomputed multiple sequence alignment (MSA), and an edge between two nodes is defined as the pair of sequences having similarity greater than a specified threshold. Similarity is defined using percent identity and calculated from the precomputed MSA.

CHISEL adapts COBALT in the following ways: (i) **Three way partition** — generates train, test, and validation sets, extending COBALT’s notion of a bipartite independent pair to tripartite independent sets; (ii) **Unaligned full length sequences** — nodes represent unaligned full length sequences instead of aligned regions from an MSA; (iii) **Edge definition** — an edge is defined based on statistically significant similarity (through E-value) instead of a percent identity threshold.

We organize the database splitting procedure into three phases: (i) building the validation and test sets; (ii) de-duplicating validation and test sets; (iii) growing the train set.

### 2.2 Phase 1: Building the validation and test sets

The first phase builds the validation and test set from the input sequence database using specified maximum sizes for these two sets. Algorithm 1 outlines this procedure, which returns the validation set, test set, sequences placed in train until this point, and sequences discarded until this point. It is possible for the input sequence database to be exhausted before reaching the maximum size limits, resulting in fewer sequences for the two sets.

**Algorithm 1.**
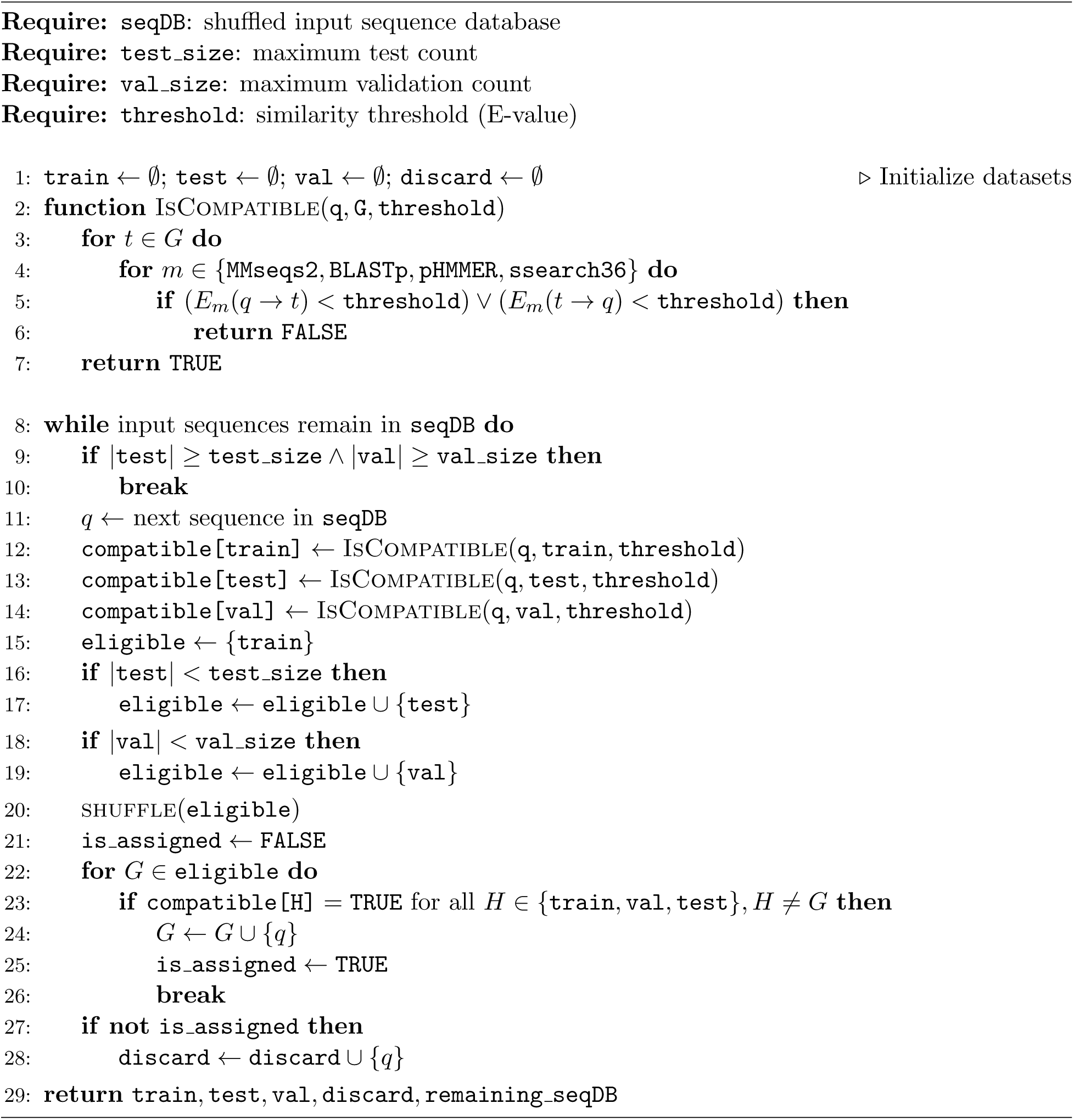
BuildTestVal(seqDB, test_size, val_size, threshold)

### 2.3 Phase 2: De-duplicating validation and test sets

To reduce redundancy within the validation and test sets which can potentially inflate any evaluation metric, we de-duplicate both sets to remove sequences with statistically significant similarity that are greater than 50% identical to each other, computed by the pairwise sequence alignment tool pHMMER.

This procedure is outlined in Algorithm 2 and the logic is similar to phase 1 with the following modifications to the definition of an edge: (i) **percent identity (PID)** an edge now requires two conditions to be satisfied – (`PID >` 50%) ∧ (`E-value < 0.01`). PID between two sequences *s*_1_ and *s*_2_ is defined as the number of exactly matched amino acids divided by the shorter of s_1_ and s_2_; (ii) **only pHMMER** — this is a quick de-duplication step, so we restrict the tool set to just pHMMER. The input database is traversed in order, and a sequence is retained only if it has no edge to any previously accepted sequence.

Since this phase removes sequences from validation and test, the final sets will contain fewer sequences than the specified maximum sizes for validation and test in phase 1.

### 2.4 Phase 3: Growing the train set

After phase 2, the test and validation sets have been finalized. The final phase deals with growing the train set, so each query sequence only needs to be checked for acceptance to train (i.e. no edges to a sequence in test or validation sets). This procedure processes the input database from the sequence where phase 1 ended, using an edge definition matching that of phase 1 (Algorithm 3).

Algorithms 1-3 are presented as pseudocode in a conceptually simple form for clarity. Their actual implementation includes several optimizations for speed and efficiency which are described in section 6.3.

## 3 Results

### 3.1 Dataset release

We use CHISEL to split two large protein sequence databases URP (∼ 81M sequences from Pfam 37.2) and BFD (∼ 2.2B sequences) and release corresponding train, test, and validation sets.

**Algorithm 2.**
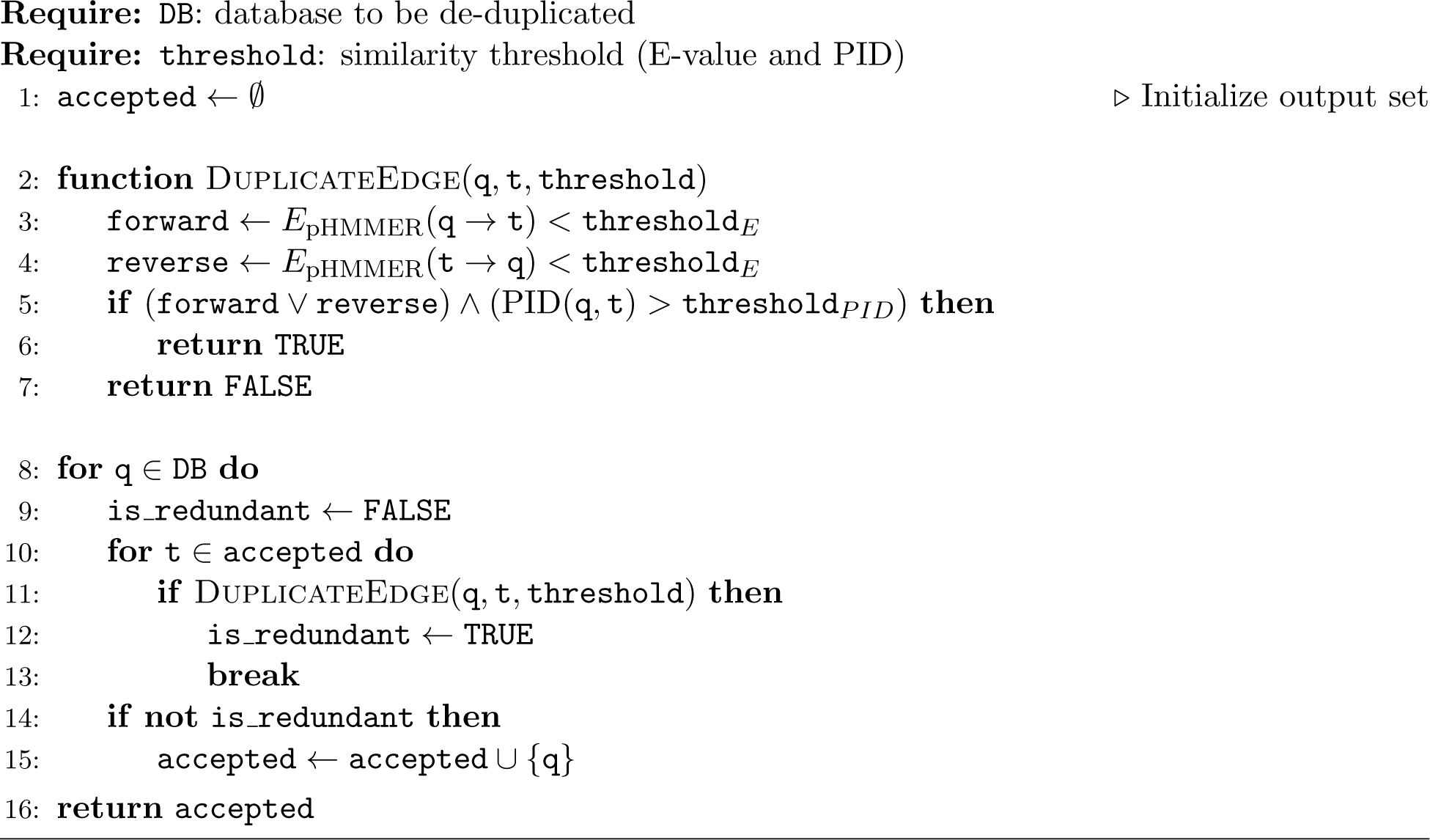
DeDuplicate(DB, threshold)

**Algorithm 3.**
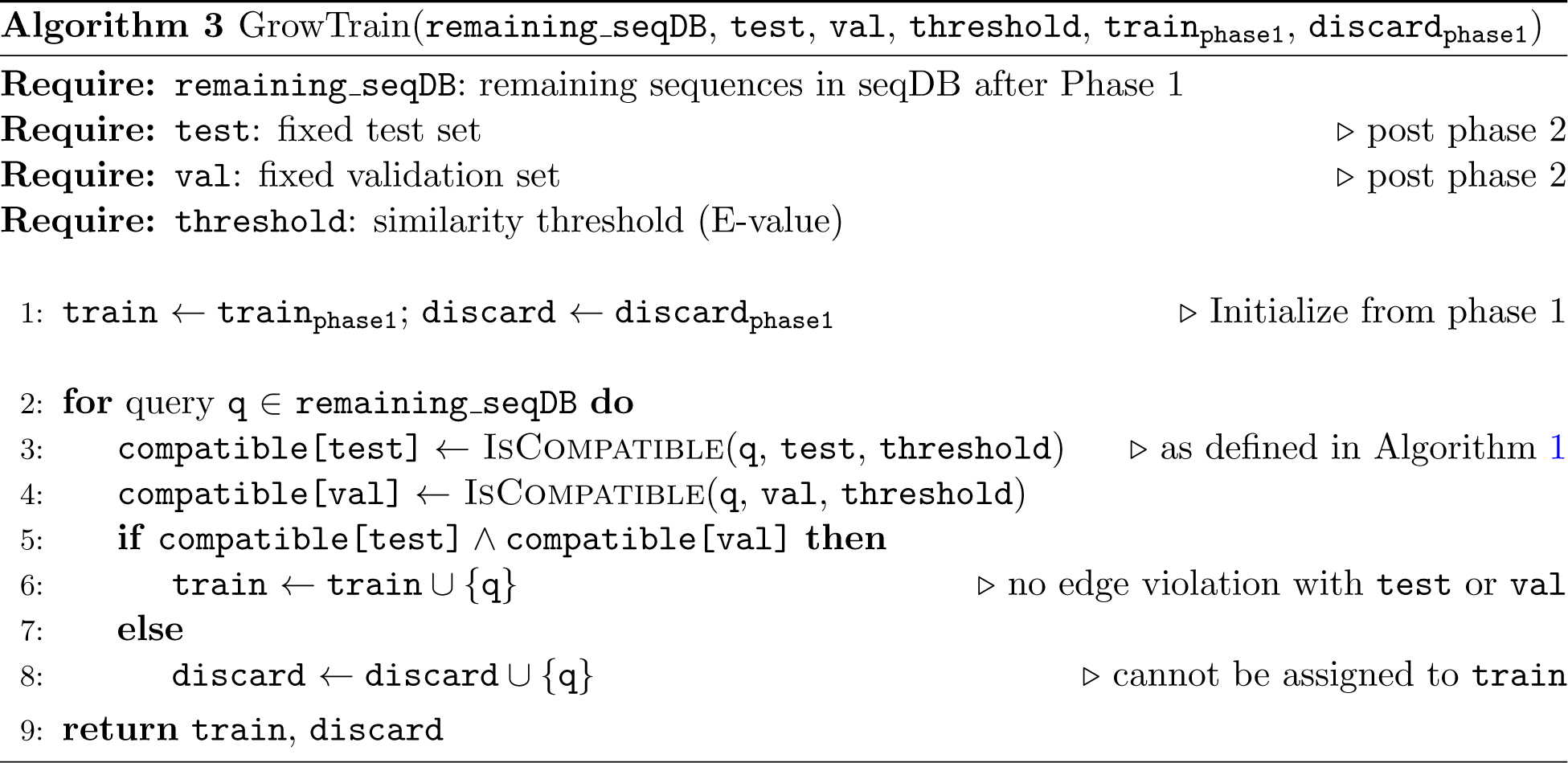
GrowTrain(remaining_seqDB, test, val, threshold, train_phase1_, discard_phase1_)

The Pfam database uses profile HMMs to define curated protein domain families where sequences belonging to the same family share homology with each other. A domain is a distinct structural and functional unit of a protein sequence that is evolutionarily conserved, and Pfam 37.2 defines 24,076 such domain families (21). We characterize the data splits by counting the number of unique Pfam families across sequences present in the train, test and validation sets.

A good data split for tasks using homology information will contain many Pfam families that have examples in both train and test sets. Table 1 shows the number of unique families in our URP and BFD data splits. Almost a third of the Pfam families are represented in our test set, of which 91% overlap with the URP train set and 96% overlap with the BFD train set.

**Table 1:** Dataset characterization.

| Attribute | URP (∼81M) | BFD (∼2.2B) |
|---|---|---|
| Train seqs | 28.9M | 1.26B |
| Test seqs | 63.2K | 63.2K |
| Val seqs | 14.8K | 14.8K |
| Train fams | 22,401 | 23,241 |
| Test fams | 7,979 | 7,979 |
| Val fams | 4,231 | 4,231 |
| Shared fams (train & test) | 7,255 | 7,650 |
| Shared fams (train & val) | 4,018 | 4,140 |
| Shared fams (test & val) | 1,788 | 1,788 |

A randomly selected sample of protein sequences that matches the size of our validation set has 5, 794 ± 26 (mean ± s.d.) unique Pfam families (averaged over 5 samples) while our data split has 4, 231 unique families. Similarly, for a random sample that matches the size of the test set, there are 10, 699 ± 66 unique families compared to 7, 979 in our data split. This shows that despite our stringent splitting procedure, the number of unique Pfam families is reduced by only ∼ 25 − 27% relative to a random sample.

The test and validation sets created while splitting URP are retained for BFD, and we only run phase 3 (growing train with a fixed test and validation set). On a single machine with 96 CPU cores and 1GB RAM per core, running phase 1 on URP took 6 hours and phase 2 took 13 minutes. Phase 3 for URP took 6 days using 5 machines each with 96 CPU cores. To split BFD, we parallelized the workload across available resources on the Harvard FAS Research Computing cluster, which took approximately 75 days across 10 machines with 96 CPU cores each (see section 6.9 for additional details on compute and parameter settings).

### 3.2 Consistency of data splits

CHISEL, like COBALT, considers sequences in a random order, a feature that produces different data splits from the same database in each run. To verify that different splits have comparable representation across Pfam families, we generated 12 independent test and validation sets and characterized them for the number of unique Pfam families at the end of phase 1 (see section 6.4 for details). On average there are 8051 ± 120 families in the test sets and 4989 ± 48 families in the validation sets. The number of common families between test and validation also stays consistent at 2014 ± 40. Generating 12 corresponding train sets at the scale of URP (∼ 81M sequences) is computationally expensive and we therefore restricted our analysis to the test and validation sets after phase 1 of CHISEL.

### 3.3 Sufficiency of test set size

By design, we aim to create a large train set and relatively small test and validation sets which only need to be representative and diverse enough to allow reliable evaluation on downstream tasks. To check whether our test set of 63.2K sequences is sufficient, we use domain-level detection sensitivity as a metric.

Ground truth domains for each sequence are obtained by annotating our test set using profile HMMs that are associated with each Pfam family (see section 6.5 for additional details).

We then build custom profile HMMs on our train set and annotate the test set again. These annotations are compared to the ground truth, for assessing domain-level detection sensitivity. This approach answers the question — how many Pfam domains in the test set can be detected by profile HMMs built on a set of remotely homologous train sequences?

We sample sequences from the test set with replacement and compute the domain detection sensitivity for each sample. Repeating this 100,000 times generates a distribution of sensitivity scores with a mean of 0.7914, a standard deviation of 0.0025, and a full width half maximum (FWHM) of 0.00582. Both standard deviation and FWHM are below a 1% sensitivity difference. Additional details on the bootstrapping method are provided in section 6.5.

### 3.4 Scaling

We benchmarked CHISEL computation time to show empirical scaling for the different phases in the pipeline and answer the following questions — (i) how do the sizes of test and validation sets impact the time needed to complete phase 1? (ii) how do the maximum sizes of test and validation sets in phase 1 correlate with the number of sequences required to achieve the required sizes? (iii) how does the time for de-duplication scale with the size of test and validation sets? (iv) how does the time for phase 3 scale with the size of the input database, for a fixed test and validation set? (v) how does the time for phase 3 scale with the size of test and validation, for a fixed database size? (vi) what proportion of time in phase 3 is spent on each filtering tool?

#### Phases 1 and 2

Total CPU hours (CPU-h) for Phase 1 increases superlinearly for large targets (Figure 1A): doubling the test size from 50K to 100K increases runtime from ∼50 CPU-h to ∼184 CPU-h (∼3.7-fold). Since train, test, and validation sets all grow during phase 1, the cost of edge detection across these sets increases as well, contributing to the superlinear increase.

**Figure 1:**
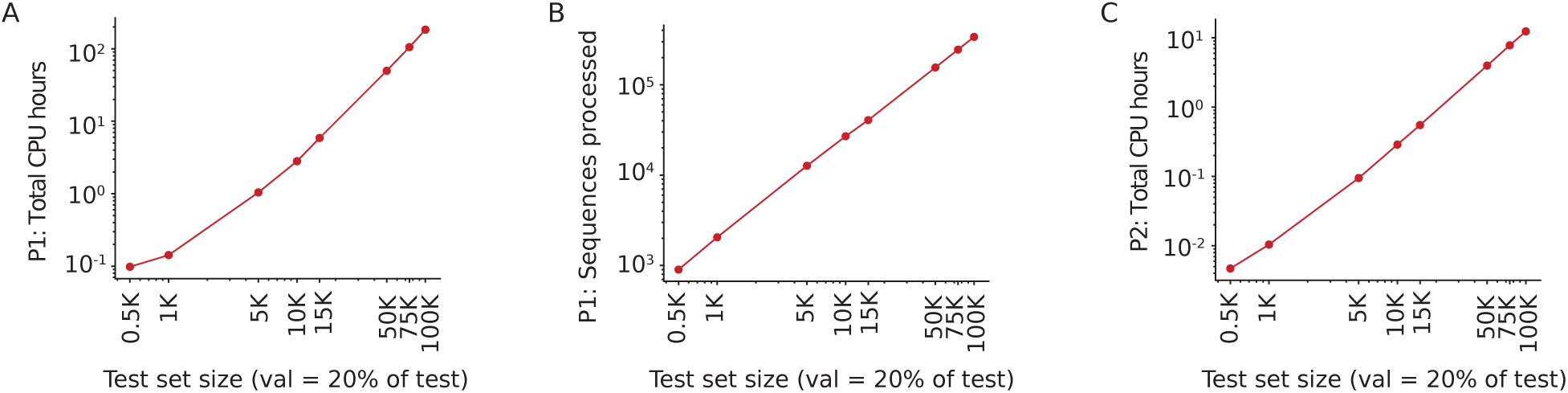
Scaling of CHISEL phases 1 and 2. (**A**) Phase 1 total CPU hours with increasing test set size. (**B**) Number of sequences processed to achieve the target test set size (validation = 20% of test) in phase 1. (**C**) Phase 2 total CPU hours with increasing test set size. Both axes are log scaled.

The number of sequences scanned in phase 1 scales approximately linearly with the target test set size (Figure 1B; log–log slope ∼ 0.96).

Compute cost for phase 2 (de-duplication) is relatively cheap — even for a 100K test set, de-duplication completes in 12 CPU-h (Figure 1C). On a single 96 core machine, this is effectively a ∼ 13 minute wall clock time compared to ∼ 6 hours for phase 1. Reported wall clock times include a combination of serial and parallel steps and will not equal CPU-h divided by the number of cores.

#### Phase 3

With a fixed 10K test set and 2K validation set, we varied the candidate database size from 1K to 1M sequences. Total CPU hours for phase 3 grows approximately linearly with database size (Figure 2A; log–log slope ∼ 0.9). At the 1M scale, individual tools rank by runtime as MMseqs2 (∼4 CPU-h), BLAST (∼8 CPU-h), pHMMER (∼25 CPU-h), and ssearch36 (∼60 CPU-h).

**Figure 2:**
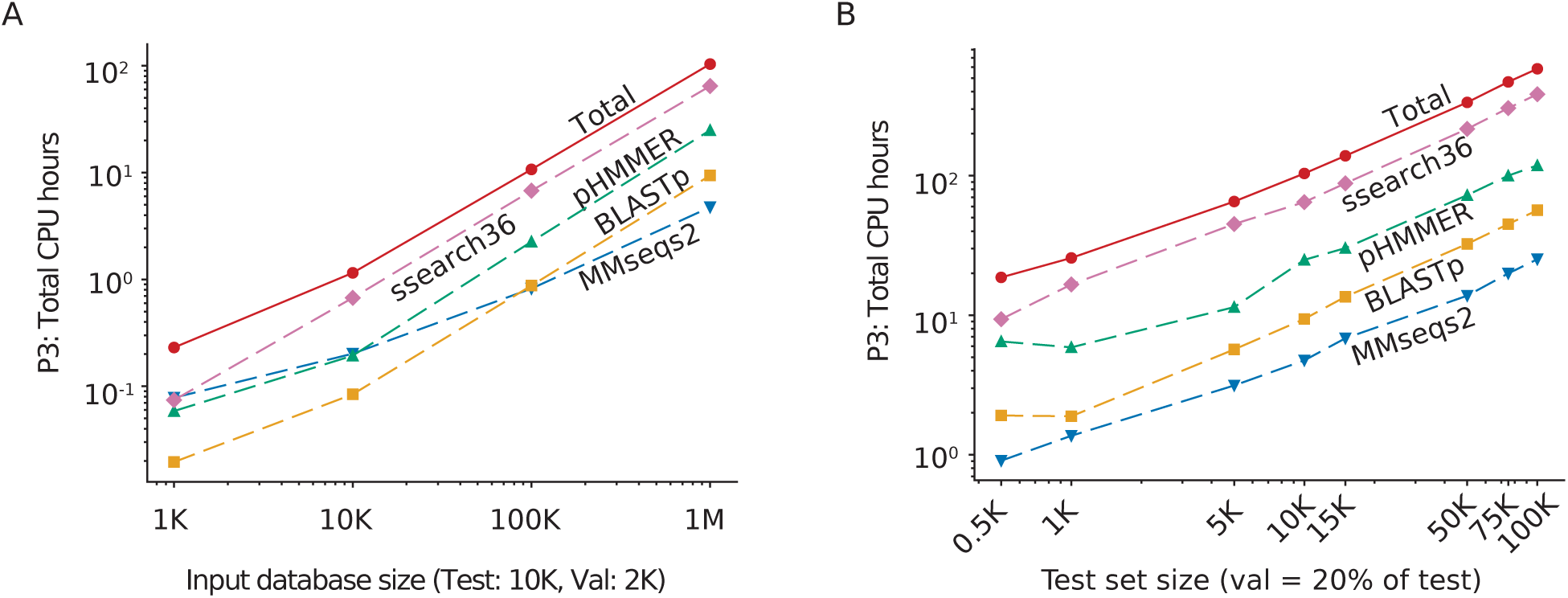
Scaling of CHISEL phase 3. (**A**) Total and per-tool CPU hours with increasing candidate database size (fixed test set of 10K and validation set of 2K). (**B**) Total and per-tool CPU hours with increasing test set size, for a fixed 1M-sequence candidate database. Dashed lines show individual tools (MMseqs2, BLAST, pHMMER, ssearch36); the solid line shows total CPU hours. Both axes are log scaled.

To show scaling over a range of test and validation sizes, we held the candidate database fixed at 1M sequences and swept over the same range of test and validation sets used in scaling experiments for phases 1 and 2. Total CPU hours again scales sublinearly with test/validation size (Figure 2B; log–log slope ∼ 0.66). For small test/validation sizes, each tool exhibits substantial fixed overhead—for example, total runtime is already ∼18 CPU-h at 500 test sequences on a 1M database. At scale, the same tool ordering emerges: MMseqs2 is fastest, followed by BLAST, pHMMER, and ssearch36.

## 4 Quantifying data leakage

We use our precomputed data split on URP (henceforth referred to as Pf train/test/val) to quantify the extent of data leakage in a protein domain annotation task – identifying structurally and functionally conserved regions in a protein which are informative of the protein’s biological role.

Sequence homology information is directly associated with domain annotation, therefore our homology based data splits allow a controlled test of generalization capability in this task. We have previously shown this effect of data leakage as a workshop contribution (23).

We use PSALM (4) to annotate domains since it uses a pre-trained pLM as part of the annotation pipeline. We train 4 pLMs from scratch in the same style as ESM-2, incorporating the training optimizations outlined in (24). Each pLM varies only in the dataset used for training: (i) clean - Pf train (ii) leaky - Pf train and Pf test (iii) leaky 10x - Pf train and 10 copies of Pf test (iv) UR50 - UniRef 50 dataset release 2021_04 (25) to approximate the starting dataset for ESM-2 (1). Using these pLMs in the pipeline, PSALM is trained for domain annotation on Pf train and evaluated for annotation sensitivity and specificity on Pf test (Figure 3A). As a control for the effect of pLM pretraining leakage, we evaluate on Pf val, which is held out from clean/leaky/leaky 10x pLM and PSALM-head training, although it is subsequently used for confidence-score calibration. See sections 6.10 - 6.13 for details on data curation, training and evaluation methodology.

**Figure 3:**
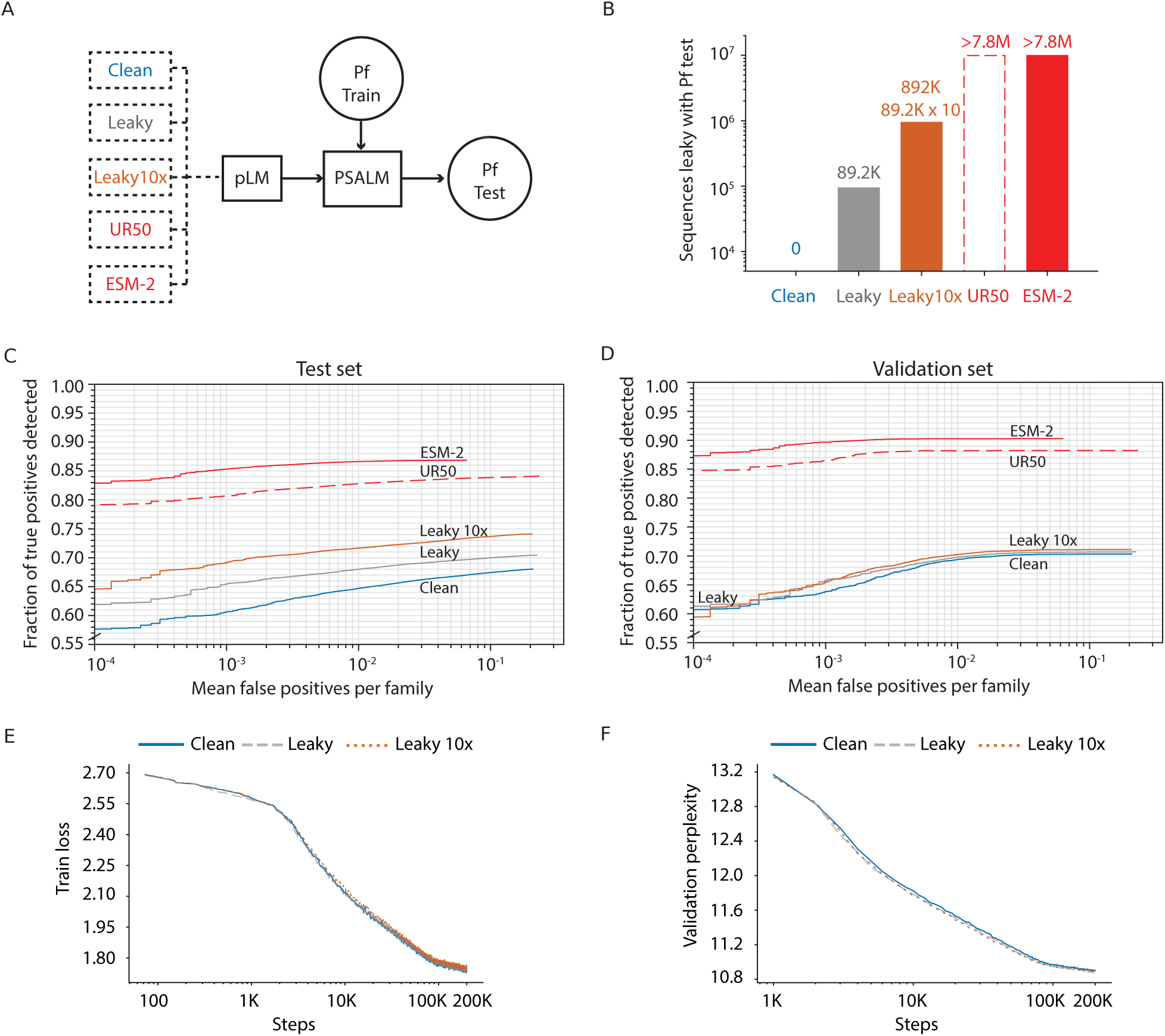
Quantifying the effect of data leakage. (**A**) Pipeline for using different pLMs and annotating sequences using PSALM. (**B**) Extent of leakage between the train set of each pLM variant and the Pf test. (**C**) Plot showing the performance of each pLM variant on Pf test. The x-axis is the mean false positives per Pfam family and the y-axis is the fraction of detected true positive domains. (**D**) Plot showing the performance of each pLM variant on Pf val. Same axes definitions as C. (**E**) Train loss for the clean, leaky and leaky 10x models. (**F**) Validation perplexity for the clean, leaky and leaky 10x models.

Figure 3B shows the extent of leakage in the training set of each tested pLM variant. By construction (see section 6.10), the leaky pLM train set contains exact sequence leakage with Pf test for 63.2K sequences and > 50% PID induced leakage for 26K sequences, accounting for a total of 89.2K leaky sequences. Leaky 10x has 892K leaky sequences (non-unique by construction) with respect to Pf test and allows us to increase the available signal from leaky sequences during pLM training. The UR50 train set has > 7.8M sequences that are leaky with Pf test (including both exact sequence leakage and homologous sequence leakage) and > 6.7M leaky sequences with Pf val (these numbers are from running only MMseqs2, adding BLASTp, pHMMER and ssearch36 would add more sequences with significant similarity).

The clean, leaky, leaky 10x and UR50 pLMs have been trained for the same number of steps (see section 6.11). PSALM models trained on each of these pLMs show that annotation accuracy on Pf test is correlated with the level of leakage present in the respective train sets, across all observed empirical E-values (Figure 3C). The leaky pLM performs consistently better than the clean pLM despite its train set having only 0.4% of leaky sequences. Adding 10 copies of Pf test boosted the available signal, resulting in further inflation of the leaky 10x variant. The large performance increase for UR50 may arise from a larger pre-training dataset, and the presence of both exact sequence leakage as well as homologous sequence leakage between the train and test set. ESM-2, which was trained starting from the same dataset as UR50 (with additional curation as outlined in (1)), but trained for 5 times the number of steps, reaches a detection sensitivity of 0.83 at strict empirical E-values like 10*^−^*^4^, which is a typical operating regime for annotation tools, whereas the clean pLM reaches a sensitivity of 0.57 at the same empirical E-value threshold.

Our negative control using the held out set Pf val shows that the clean, leaky and leaky 10x pLMs result in nearly identical performance across the range of empirical E-values since their training sets have no leakage with respect to Pf val (Figure 3D). Both UR50 and ESM-2 whose training sets are leaky with respect to Pf val, show increased domain detection sensitivity. Therefore, data leakage does not test generalization capability to sequences that are out of distribution with respect to the train set.

Despite the demonstrated effect of leakage on domain detection sensitivity, standard pLM training metrics such as train loss and validation perplexity are nearly identical for the clean, leaky, and leaky10x pLMs (Figure 3E-F). UR50 is not a fair comparison here since its pre-train set has leakage with respect to Pf val, the validation set used during pLM training.

## 5 Discussion

We present CHISEL, a homology-informed sequence database splitting tool which allows partitioning of large datasets into a rigorous train, test, and validation split with the guarantee that no pair of sequences across these splits have detectable pairwise sequence similarity between them using the pHMMER, MMseqs2, BLASTp and Smith-Waterman (ssearch36) methods. By applying our pipeline to large sequence databases (URP and BFD), we release a train/test/validation split with these guarantees, that can be used to evaluate the ability of machine learning models to learn homology information from sequences in the train set and generalize to sequences in the test set. We believe that our released data splits will help train better protein language models and evaluate downstream tasks with minimal contamination from information leakage as shown in our analysis of a protein domain annotation task.

## 6 Methods

### 6.1 Hardware, software and database versions

All CHISEL benchmarks are run on AMD EPYC 9654 processors running at 2.4 GHz, with 192 available cores and 8GB RAM per core. The pHMMER modifications are written entirely in C to facilitate calling subroutines from HMMER 3.4 for efficiency. The external tools MMseqs2 16-747c6, BLAST 2.15.0 and FASTA 36.3.8i are called from command line with no modifications to their source code. We provide bash scripts that will run the entire pipeline end to end including external tools. UniProtKB reference proteomes database is sourced from Pfam release 37.0 (provided only with the major release 37.0 and not minor releases like 37.2 https://ftp.ebi.ac.uk/pub/databases/Pfam/releases/Pfam37.0/) and the BFD database is downloaded from the Google cloud mirror (https://bfd.mmseqs.com/bfd_metaclust_clu_complete_id30_c90_final_seq.sorted_opt.tar.gz). UniRef 50 is sourced from https://ftp.uniprot.org/pub/databases/uniprot/previous_releases/release-2021_04/uniref/uniref2021_04.tar.gz.

### 6.2 Pairwise alignment of sequence A and B

Pairwise sequence similarity tools like pHMMER, MMseqs2 and BLASTp use heuristics. This can introduce asymmetry when comparing sequence A to B and sequence B to A. Further, while all tools use a symmetric substitution matrix like BLOSUM62 (26) to score hits, the E-value calibration from these scores can induce asymmetry. We use bidirectional comparisons to address asymmetry and rule out detectable homology.

### 6.3 Optimizations

#### Bidirectionality

To address the asymmetry of comparing sequence A to B and B to A, we first run a tool on all sequences in one direction followed by the reverse direction, since switching directions per sequence is computationally expensive due to random memory access patterns and streaming.

#### Tool modifications

We have modified the pHMMER source code to allow the following: (i) move to the next query sequence after detecting the first edge (early stopping); (ii) compute percent identity as part of the pHMMER pipeline; (iii) parallelize processing of the query sequence database across available CPU cores.

The other tools (MMseqs2, BLASTp, ssearch36) have not been modified. We run each tool sequentially as follows: (i) check a pair of data partitions against each other in both directions (for example, compare test against validation and validation against test) to report all sequence pairs that share an edge; (ii) remove the set of offending sequences from the desired partition.

#### Phase 1 pHMMER chunking

Instead of checking a single query at a time, we consider a chunk of queries for assignment to a group (G_1_) at once. Any rejected queries are tested against the second group (G_2_) and the remaining queries are checked with the third group (G_3_). Finally, queries from the chunk that failed assignment to any group are discarded.

#### Phase 3 parallelization

The grow train phase treats the test and validation sets as fixed, and assigns valid query sequences only to the train set. Therefore, each query assignment is an independent task and can be parallelized across available CPU cores in our modified pHMMER implementation. For the other tools, we use their native parallelization across CPU cores.

#### Phase 3 tool ordering

Tools are run in the order of decreasing speed (MMseqs2, BLASTp, pHMMER, ssearch36) to allow the slower tools to operate on databases pruned by previous tools.

#### Database sharding

Phase 3 of growing the train set can be parallelized across machines by operating on shards of the dataset. Creating as many shards as available machines achieves maximum efficiency. Shards are also useful when dealing with memory limited compute, since our pHMMER modifications require the entire input database to be loaded into memory.

### 6.4 Generating multiple data splits

To assess the consistency of data splits, we generated 12 independent test and validation sets. We set the maximum test and validation sizes to 100K and 20K respectively. Since URP consists of ∼ 81M sequences, we shuffle the database only once and select 12 different chunks of 1M sequences as the input database for each independent run of phase 1 in the splitting procedure to produce 12 different validation and test sets. These sets are further characterized for the number of unique Pfam families they contain. We use the official Pfam domain annotations for each sequence in the set to characterize the number of unique domains and look for consistency in these numbers.

### 6.5 Bootstrapping procedure

We use domain annotation sensitivity (percentage of the 36, 437 ground truth domain annotations detected in our test set using profile HMMs built on our train set) as the evaluation metric for bootstrapping.

Pfam families are defined by profile HMMs built on a curated set of seed sequences. Since this set defines the entire family, it is built on sequences that are homologous to both our train and test sets. We use HMMER with family specific gathering thresholds to obtain ground truth domain annotations, which correspond to Pfam’s curator-specified, high confidence domain annotation (through the `--cut_ga` flag in HMMER).

We then extract domain slices from each full length protein sequence in our train set, group them by their annotated Pfam family, align them to their corresponding Pfam seed models using `hmmalign` command from HMMER, and build new profile HMMs using the `hmmbuild` command from HMMER and use these to annotate domains for all sequences in the test set. Since these are custom profiles, we cannot use curated thresholds through the `--cut_ga` flag. Instead we set the E-value (`-E, --domE`) to be 0.01 on a search space (`-Z, --domZ`) the size of URP (81, 514, 348).

The bootstrapping procedure samples a set of sequences from the test set with replacement, and computes the annotation sensitivity on the sampled set. An annotation is a triplet of the form (domain family, start coordinate, stop coordinate). We define a correct annotation as satisfying both family name match and reciprocal mid point overlap —the ground truth annotation and custom profile annotation should have mid points that lie within the envelope of the other (envelope is the length spanned by start and stop coordinates). This procedure is repeated 100, 000 times to obtain a distribution of annotation sensitivity on the test set. This distribution has a mean of 0.7914, with standard deviation of 0.0025 and a full width half maximum of 0.00582 which are both smaller than a 1% difference in annotation sensitivity.

### 6.6 Filtering with MMseqs2

To filter sequence pairs across two datasets D_1_ and D_2_, we create MMseqs2 readable databases for both, search each dataset against the other, gather sequences belonging to the group we intend to remove from and finally create a filtered dataset. Since MMseqs2 uses a K-mer frequency based approach in its pipeline, these frequencies can change after one round of filtering. We iteratively apply the MMseqs2 filtering step until there are no sequences to remove.

Database size specification is not available in MMseqs2 since it is inferred from the provided input file. When working with shards of a sequence database, we need the E-value threshold to reflect expected false positives on the total number of sequences in the database (we fix this to the number of amino acids in the URP database), not just the shard under consideration. We therefore adjust the E-value threshold (E*_MM_* ) to mimic the required database size, using the formula

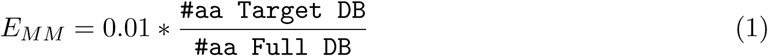

where Target DB is the sequence database shard that is being filtered, Full DB is URP, and #aa is the number of amino acids.

### 6.7 Filtering with BLASTp

To filter sequence pairs across two datasets (*D*_1_ and *D*_2_) using BLASTp, we use an E-value threshold of 0.01 and provide the size of the full sequence database in ‘number of amino acids’ as required by the tool (we set this to be the size of URP in all our splits). First we create BLAST readable databases, search each dataset against the other, gather the sequences from the group we intend to remove from and finally create a filtered dataset. We set the `-max_target_seqs` argument to be larger than the size of our dataset to retrieve all offending pairs in a single iteration.

### 6.8 Filtering with ssearch36

We use the accelerated Smith-Waterman implementation from the FASTA tool suite, `ssearch36` (20). Filtering datasets D_1_ and D_2_ using this tool involves a bidirectional search between both (E-value threshold of 0.01), gathering offending sequences, and creating a filtered dataset (similar to section 6.7).

### 6.9 Compute for URP and BFD splits

We shard the datasets into 1M sequences per file, resulting in 82 files for URP and 2, 205 files for BFD. All reported times are on machines, with AMD EPYC processors, 192 cores, and 8GB RAM per core. In phase 1 of building the test and validation sets, we set the maximum sizes to be 20K validation and 100K test sequences, processing the input database with chunk size 96. We allocate 96 cores for the job with 1GB RAM per core. To measure time, we look at the total CPU-h utilization reported by the bash time command, and its reported wall clock time. Phases 1-3 have a mix of sequential and parallel steps, therefore wall clock time is typically higher than CPU-h divided by allocated cores.

Phase 1 took 6 hours wall time (184 CPU-h) to complete. Phase 2 of de-duplicating the test and validation sets took 13 minutes wall time (12 CPU-h). Phase 3 of growing the train set took 8 hours wall time (593 CPU-h) for an input database of size 1M against the test and validation set obtained from phase 2. This was scaled across machines based on the total number of input database shards.

### 6.10 Data curation

The precomputed CHISEL split on URP produced 28.9M train sequences, 63.2K non-redundant test sequences and 14.8K non-redundant validation sequences. For the clean, leaky and leaky 10x pLM variants used in quantifying data leakage on domain annotation, we cluster the 28.9M sequences at 90% identity to remove closely related sequences, yielding 24M sequences (Pf90 train). The released precomputed CHISEL split numbers differ from the expected output of Algorithms 1-3 as written, for two historical reasons: (i) CHISEL was initially designed to provide a split using only pHMMER. MMseqs2, BLASTp and ssearch36 were a later addition. Algorithm 1, with `test_limit` and `val_limit` set to 100K and 20K respectively, indeed produced 100K and 20K sequences in the set using pHMMER alone. Adding the other tools brought these sets down to 89.2K and 17.8K; (ii) The de-duplication phase is presented as phase 2, but this was a later addition to the pipeline to ensure results are not biased by redundant sequences. Therefore, grow train (currently phase 3) was completed against the non de-duplicated set of 89.2K test and 17.8K validation sequences. None of these differences affect the guarantees of the data split.

The number of test sequences is small relative to the train set. For the leaky and leaky 10x pLM variants, we induce leakage by using the test set obtained prior to redundancy filtering (phase 2 of CHISEL), yielding 89.2K sequences. This allows us to increase the proportion of leaky signal in the dataset by retaining closely related sequences.

The UR50 pLM uses the 50M sequences in UniRef50 dataset (release 2021_04) to ensure that the dataset is comparable to the starting point of the ESM-2 training selection pipeline.

For the downstream domain annotation task using PSALM, the train set is Pf90 train regardless of the pLM variant used in the pipeline. All evaluation is done on the 63.2K test set obtained after all three phases of CHISEL on URP.

### 6.11 pLM training

Our goal is to compare pLMs that are trained on data with varying extent of leakage with the test set. We use the ESM-2 650M parameter architecture for all pLMs and train them with the masked language modeling objective. Sequences are cropped to a maximum of 1024 residues resulting in an effective batch size of 1.1M tokens. We use the Adam optimizer with (*β*_1_, *β*_2_, *ɛ*) = (0.9, 0.95, 10*^−^*^8^), gradient clipping at 0.5, and weight decay of 0.01. Following the optimized training settings from (24), we mask 15% of tokens and use a cosine learning-rate schedule for the first 100K steps. Over 2,500 warmup steps the learning rate reaches a peak of 4 × 10*^−^*^4^ and decays to 4 × 10*^−^*^5^ by step 100K. Subsequently, the learning rate is held constant. We match compute for the clean, leaky, leaky 10x and UR50 pLMs and train them for 200K steps under this optimized training recipe. The comparable number of steps for ESM-2 is ∼1M, so our pLMs are being compared at 20% of training steps relative to ESM-2. The pLM training stage for each model tracks standard metrics of train loss, validation loss, and validation perplexity.

It is computationally expensive to train all 4 pLMs from scratch for 1M steps. We judged that the shorter 200K step training was sufficient to evaluate data leakage effects. We also verified that our UR50 pLM trained for 750K steps (75% of the equivalent steps for ESM-2 in our training recipe) reaches an annotation sensitivity of 0.863, almost equal to ESM-2 value of 0.866 at an E-value of 0.01.

On a single node of 4 NVIDIA H200 GPUs with 64 available CPU cores, training a single pLM for 200K steps took ∼20 days.

### 6.12 PSALM training

The PSALM pipeline uses the embedding produced by a pLM and passes it to an MLP classifier. A probabilistic decoder then turns position wise predictions into domain calls. Finally, a confidence score for each domain call is obtained through a gradient boosted decision tree built on the features associated with each domain call.

We deviate from the stages of PSALM training — pLM fine tuning is omitted since we are explicitly evaluating the effect of a pre-trained pLM on a downstream task. We train the MLP for one epoch (∼145K steps) with a learning rate of 5 × 10*^−^*^4^ using the Adam optimizer with (*β*_1_, *β*_2_, *ɛ*) = (0.9, 0.999, 10*^−^*^8^), gradient clipping at 1.0, and weight decay 0.01.

As outlined in PSALM, the decision tree requires examples of true and false positive domain calls. True positives are obtained from the validation set, with the same validation set used to calibrate the decision tree for each model. Thus, while the validation set is not held out from the entire pipeline, it remains held out from pLM and PSALM head training, which are the components being compared. False positives are generated by running the trained PSALM model on 9M synthetic negative protein sequences and gathering all called domains. This procedure is carried out for the final model produced by each tested pLM variant. The decision tree for each model is built on these examples.

On a single node of 4 NVIDIA H200 GPUs with 64 available CPU cores, this procedure took ∼18 hours for each tested model.

### 6.13 Evaluation

All models are evaluated on the test set produced after splitting URP using CHISEL - Pf test containing 63.2K sequences. The control evaluation is on the corresponding validation set - Pf val containing 14.8K sequences.

For each model, we sweep over confidence score thresholds from the decision tree and evaluate the sensitivity of the model at each threshold. Independently, a set of 200K synthetic negative sequences are chosen to benchmark false positives at these different score thresholds. Lengths for these 200K sequences are sampled from the empirical length distribution of SwissProt release 2021_05, and residues are generated i.i.d. from the SwissProt background amino-acid frequencies. Figures 3C-D plot the (sensitivity, mean false positives per family) pairs obtained from a sweep across 1000 score thresholds. At each score threshold, the empirical E-value (mean false positives per family) is calculated as the total number of false positive domain calls across the 200K synthetic sequences divided by the 22,401 Pfam families (the number of unique families in the train set). This is the same analysis style used by the authors of (4).

## 7 Acknowledgments

All tool development, testing and benchmarking was run on the Cannon cluster supported by the FAS Division of Science, Research Computing Group at Harvard University. We thank Nicholas P. Carter for guidance on compute efficient usage of HMMER and in brainstorming the broad CHISEL workflow.

## 8 Data availability

CHISEL: https://github.com/Protein-Sequence-Annotation/chisel

Precomputed data split and leakage analysis model weights: https://huggingface.co/collections/ProteinSequenceAnnotation/data-leakage

pLM training: https://github.com/Protein-Sequence-Annotation/pLM-training

PSALM: https://github.com/Protein-Sequence-Annotation/PSALM.

Leakage analysis code: https://github.com/Protein-Sequence-Annotation/leakage_analysis

